# Precise phenotypic antimicrobial susceptibility testing against *Mycobacterium abscessus*

**DOI:** 10.64898/2026.12.09.772485

**Authors:** Husain Poonawala, Myles E. Kenny, Hidetomi Nitta, Kathleen Davis, Vinicius Calado Nogueira de Moura, Charles L. Daley, Bree B. Aldridge

**Author notes:** Husain Poonawala. **Email:**.

## Abstract

*Mycobacterium abscessus* is a highly drug-resistant organism that is responsible for difficult-to-treat infections in vulnerable patients. Antimicrobial susceptibility testing (AST) methods used in clinical laboratories rely on imprecise metrics and are unsurprisingly neither reliable nor useful for selecting antibiotics other than clarithromycin when designing multidrug treatment regimens. Because dose-response curves allow the precise measurement of antibiotic activity, we hypothesized they could be used to develop a novel *M. abscessus* AST method better than existing methods used in patient care. We generated 6335 dose-response curves using eleven antibiotics tested against type strains (*Mycobacterium abscessus* subspecies *abscessus* ATCC 19977 and *Mycobacterium peregrinum* ATCC 700686) and 15 clinical strains of *Mycobacterium abscessus* from all three subspecies with smooth or rough colony morphology with different clarithromycin and amikacin susceptibility profiles. The formation and quality of dose-response curves (measured using *R^2^*) depended on growth (measured using OD_600_) in the antibiotic-untreated wells (OD_unt_) and improved as the median OD_unt_ increased. Rough morphology strains had lower OD_unt_ than type strains and smooth morphology strains at corresponding time points; normalizing the IC_50_ (antibiotic concentration at 50% growth inhibition) by the median OD_unt_ identified a linear relationship between growth and antibiotic activity and allowed strain-specific measurement of antibiotic activity. Increases in antibiotic concentration at 75% (IC_75_), 90% (IC_90_), and 95% (IC_95_) growth inhibition identified strains with inducible clarithromycin resistance with only five days incubation, faster than the 14-day standard-of-care. Our results demonstrate that dose-response curves can form the basis of a novel *M. abscessus* AST method for rapid strain-specific antibiotic selection.

## Introduction

*Mycobacterium abscessus* is a species of rapidly growing nontuberculous mycobacteria (NTM) that is intrinsically resistant to multiple classes of antibiotics.(1) Patients with infections due to this pathogen require extended multidrug therapy with antibiotics selected using antimicrobial susceptibility testing (AST) performed in clinical microbiology laboratories using Clinical and Laboratory Standards Institute (CLSI) methodology.(2) AST is performed using broth microdilution in 96-well plates with minimum inhibitory concentration (MIC) values read after 3–5 days incubation; MICs are read at day four or five for slower growing strains if there is inadequate growth in the positive control well on day three.(3)

There are three major limitations of *M. abscessus* AST. First, identifying clarithromycin susceptibility (which predicts treatment outcomes) is complicated. (3–5) There are three subspecies of *Mycobacterium abscessus* — subspecies *abscessus* (MAB), subspecies *bolletii* (MBOL), and subspecies *massiliense* (MMAS). *M. abscessus* AST methods need to account for subspecies-specific differences in inducible clarithromycin resistance while also being able to detect acquired clarithromycin resistance (Table 1).(2) Second, *M. abscessus* AST results are unhelpful in selecting or predicting treatment outcomes for the six guideline-recommended drugs other than clarithromycin.(3, 4, 6, 7) Third, *M. abscessus* AST is available only in reference laboratories, with results taking weeks or months to return. The complexity, poor predictive value, and long turnaround times of existing AST methods impede efforts to improve outcomes for patients with *M. abscessus* infections.(4)

**Table 1.**
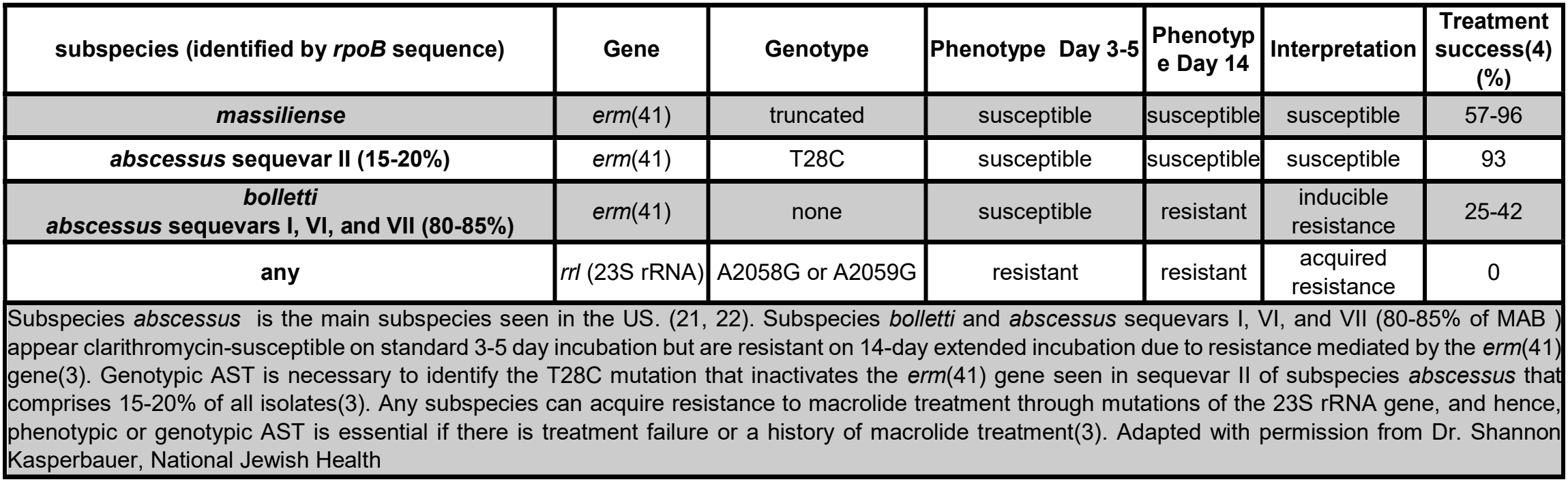
Clarithromycin resistance, AST interpretation, and clinical significance. (**3, 5**)

Technical challenges in performing *M. abscessus* AST include trailing endpoints, drug instability, the need for extended incubation, the lack of breakpoints for promising drugs, and the unsuitability of methods other than broth microdilution.(8) *M. abscessus* colonies can be either smooth or rough morphology; rough morphology colonies pose an additional technical challenge as they are hydrophobic (due to the loss of glycopeptidolipid), forming clumps that require the use of mechanical methods to break them apart when performing AST.(1, 3) Additionally, rough morphology clinical strains grow more slowly than smooth morphology strains and therefore have a longer doubling time.(9) Paradoxically, even though colony morphology influences AST procedure and affects patient outcomes, it is not incorporated into interpretation of AST results or antibiotic selection as morphology does not impact MIC.(3, 4, 10, 11) We hypothesize that imprecise measures of bacterial growth (measured by semiquantitative assessment using visual inspection performed by an unaided eye) and antibiotic activity (measured using the MIC, which can vary fourfold on repeat measurement) may obscure the impact of colony morphology on antibiotic activity.

A novel AST method for *M. abscessus*, therefore, needs to overcome the technical challenges of broth microdilution methods, detect all types of clarithromycin resistance, and accommodate strain heterogeneity and colony morphology. Using type strains of *M. abscessus* and *Mycobacterium peregrinum*, we have shown that dose-response curve metrics such as the IC_50_ (antibiotic concentration at 50% growth inhibition) obtained under CLSI growth conditions are more precise than the MIC and can rapidly identify inducible clarithromycin resistance.(7) An AST method that generates reliable and precise measurements has the potential to improve pharmacokinetic and pharmacodynamic studies of *M. abscessus* and ultimately lead to improved treatments and better patient outcomes.(8, 12) In this study, we used 11 antibiotics to generate dose-response curves against a variety of clinical strains from all three subspecies, with different clarithromycin and amikacin resistance determinants, and both smooth and rough morphologies to make targeted measurements of antibiotic activity and bacterial growth and demonstrate the promise of dose-response curves for *M. abscessus* AST.

## Results

The goal of our study was to use clinical strains with a variety of resistance patterns and both colony morphologies to establish quality control metrics and determine the performance of dose-response curves for *M. abscessus* AST. We performed experiments with 15 clinical strains of *M. abscessus* that had previously undergone phenotypic AST according to CLSI standards, with next-generation sequencing of the *erm*(41), *rrl*, and *rrs* genes to determine inducible clarithromycin resistance, constitutive clarithromycin resistance, and amikacin resistance, respectively (Table S1).(13) We also used type strains of *Mycobacterium abscessus* subspecies *abscessus* ATCC 19977 (MAB ATCC) and *Mycobacterium peregrinum* ATCC 700686 (MPER ATCC), which are quality-control strains for rapidly growing NTM AST.(3, 6)

We performed 107 experiments with eight biological replicates for the two type strains (MAB ATCC and MPER ATCC), and at least six biological replicates for the 15 clinical strains. We obtained plate reads for each experiment at 72, 96, and 120 hours for a total of 321 plate reads. We excluded seven plate reads with median OD_unt_ values less than or equal to zero, indicating experimental error or inadequate growth. Of the 314 remaining plate reads, we had 24 for each type strain and 18 for each clinical strain, except for CF00067 (17 plate reads) and CF00160 (15 plate reads). Some MAB ATCC and MPER ATCC dose-response curve metrics (IC_50_ for all antibiotics and IC_75_, IC_90_, and IC_95_ for clarithromycin) used below were published previously; analyses using the OD_unt_ are new to this publication.(7) Details of strains are given in Table S1.

### The OD_unt_ enables measurement of growth differences between smooth and rough morphology strains

We hypothesized that the OD_600_ readings of antibiotic-untreated wells (OD_unt_) could identify strain-specific and time-dependent differences in growth. We calculated the median OD_unt_ (minimum of 22 values per plate) for each strain at each of the three time points for type strains (MAB ATCC and MPER ATCC) and clinical strains. The median OD_unt_ distribution differed by morphology, with greater spread and lower values for rough morphology strains than for smooth morphology strains at each time point (Fig. 1A and Fig. S1A and S1B); MAB ATCC and MPER ATCC showed growth similar to that of smooth morphology strains. The median of all median OD_unt_ for smooth morphology clinical strains was 0.094 at 72 hours, 0.141 at 96 hours, and 0.21 at 120 hours; corresponding values for rough morphology clinical strains was 0.019, 0.053, and 0.078, respectively. These results are consistent with differences in growth between rough and smooth morphology strains.

**Figure 1:**
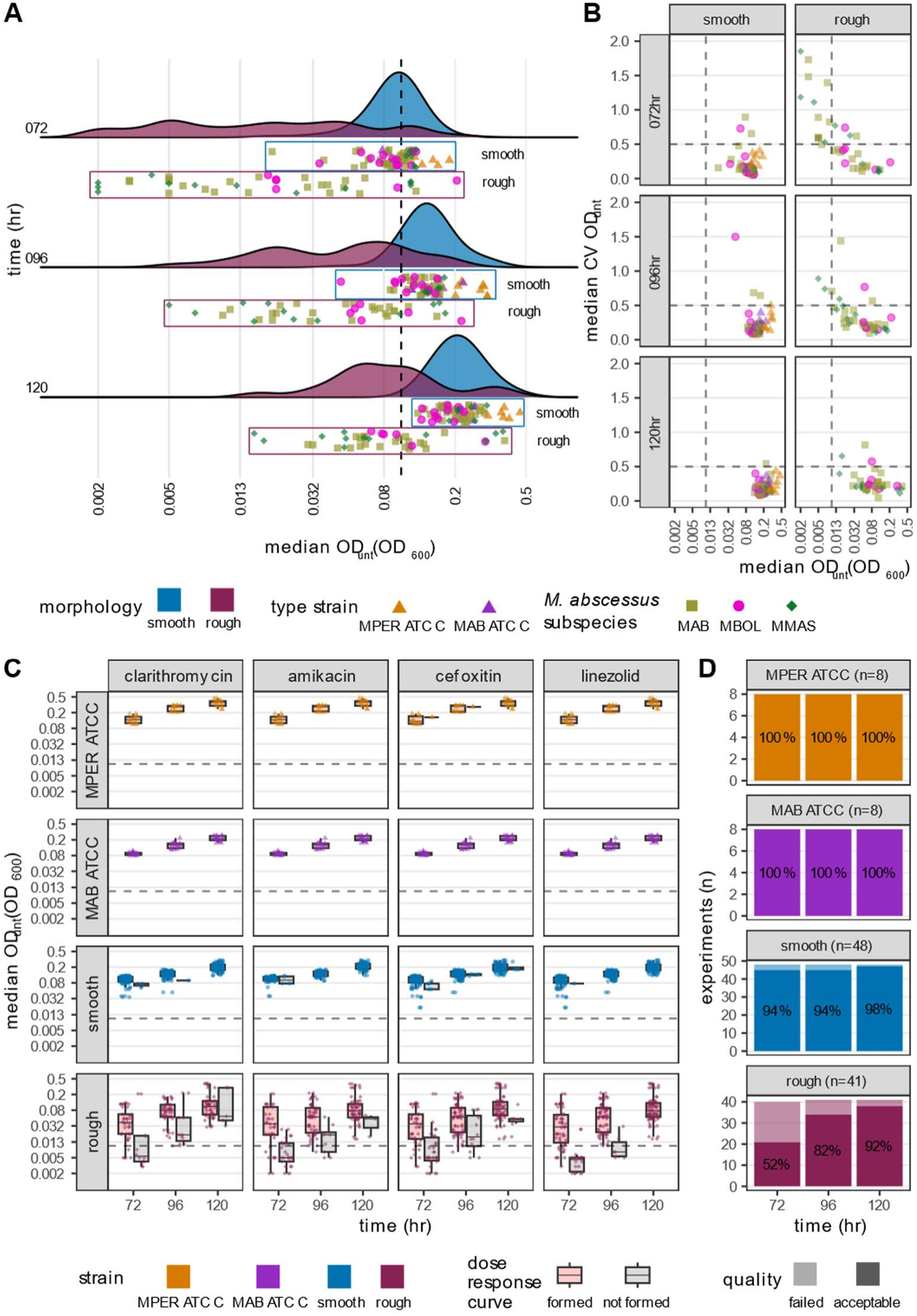
Relationship of growth in antibiotic-untreated wells and formation of dose-response curve. (A) Median OD_unt_ at successsive time points for type strains and clinical strains. We included the type strains *Mycobacterium peregrinum* and *Mycobacterium abscessus* subspecies *abscessus* within the density plot for smooth morphology strains. Unique color-shape pairs represent each of the type strains and the subspecies of the clinical strains. The vertical dashed line corresponds to an OD_unt_ of 0.1 (B) Variability of OD_unt_ measurements (calculated using the median coefficient of variation; median CV) in relation to growth (calculated using the median) across smooth and rough morphology strains at each time point. The dashed lines represent the thresholds for the median OD_unt_ (0.01) and median CV OD_unt_ (0.5) (C) Distribution of median OD_unt_. We used visual inspection of each dose-response curve for four antibiotics (for which we consistently obtained high quality results) to determine the median OD_unt_ threshold below which dose-response curves were unlikely to be formed. We set the threshold at 0.01, represented by the horizonal black line. (D) Number of experiments meeting the thresholds of 0.01 for minimum median OD_unt_ and 0.5 for maximum median CV OD_unt_ for type strains and clinical strains at each time point. There was one fewer experiment at 72 hours for rough morphology isolates. MPER ATCC, *Mycobacterium peregrinum* ATCC 700686; MAB ATCC, *Mycobacterium abscessus* subspecies *abscessus* ATCC 19977; smooth, smooth morphology clinical strains; rough, rough morphology clinical strains; MAB, *Mycobacterium abscessus* subspecies *abscessus;* MMAS, *Mycobacterium abscessus* subspecies *massiliense;* MBOL, *Mycobacterium abscessus* subspecies *bolletii;* OD_600_ optical density at 600 nm; OD_unt_, background-adjusted OD_600_ of antibiotic-untreated wells; median CV OD_unt,_ median coefficient of variation of OD_unt_; hr, (hour).

Figure S1A shows the OD_unt_ of individual strains as a density plot, and S1B shows a histogram of the number of experiments in each OD_600_ category at each time point. Rough morphology strains took 120 hours to reach the OD_unt_ attained by smooth morphology strains at 72 hours, with some strains (CF00067 and CF00121) showing particularly poor growth (Fig. S1A and S1B). The median coefficient of variation of the OD_unt_ (median CV OD_unt_) decreased as the median OD_unt_ increased and was higher for rough morphology strains than for smooth morphology strains at all three time points, suggesting higher variability in measuring cell density at low OD_unt_ (supplementary data and Figs. S1B and S1C). These data suggest greater variability in measuring OD_unt_ when OD_unt_ is low.

### Dose-response curves require a minimum OD_unt_ for formation

During visual inspection of dose-response curves, we noted that some rough morphology strains did not form dose-response curves at 72 or 96 hours. Based on our observations of lower median OD_unt_ for rough morphology strains, we hypothesized that accurate growth inhibition values cannot be calculated when growth in the antibiotic-untreated wells is poor, and therefore dose-response curves cannot be generated if the OD_unt_ is low. We tested this hypothesis by visually inspecting dose-response curves for antibiotics which consistently yielded high-quality curves (Fig. 1C). We annotated each strain-antibiotic pair that did not form a dose-response curve. We then binned all dose-response curves into two categories (based on whether a dose-response curve was formed or not) and plotted the distribution of the median OD_unt_ for the corresponding experiments.

Dose-response curves were consistently formed at all time points for type strains and smooth morphology strains (Fig. 1C). We found that rough morphology strains that did not form dose-response curves at each time point had lower median OD_unt_ than strains that did form dose-response curves at the corresponding time point (Fig. 1C). The number of strains that did not form dose-response curves decreased at later time points as the median OD_unt_ increased, suggesting that a minimum amount of growth in untreated wells is necessary for dose-response curve formation. The data for individual rough morphology strains are shown in Fig. S1.

Based on the data in Fig. 1C and Fig. S1E, we set our minimum threshold for median OD_unt_ at 0.01 and the maximum acceptable median CV OD_unt_ at 0.5 (Fig. 1B). There were 278 plate reads (89%) that met these quality control criteria, including all data from the type strains and from over 90% of smooth morphology strains (Fig. 1C and Fig. S1F). Only half of the experiments with rough morphology strains met our inclusion criteria at 72 hours, with most of the excluded data coming from three strains (Fig. 1D and Fig. S1F). At 120 hours, 92% of experiments from rough morphology strains met our inclusion criteria (Fig. 1D). These findings indicate that the differences in dose-response curve formation between smooth and rough morphology strains are related to the OD_unt_.

### Dose-response curve quality improves with increase in OD_unt_

The *R^2^* measures how well the dose-response curve fits the observed growth inhibition.(7) This metric is a marker of dose-response quality and ranges from 0 to 1, with 0.75 set as the minimum acceptable value.(7) Using the same rationale for the importance of growth in antibiotic-untreated wells for the formation of dose-response curves, we hypothesized that dose-response quality would improve (as measured by an increasing *R^2^*) as the median OD_unt_ increased. We generated 6335 dose-response curves from the 278 plates reads that passed our OD_unt_ quality thresholds. Strains with resistance to amikacin (*rrs* mutations) and acquired resistance to clarithromycin (*rrl* mutations) did not produce dose-response curves, leaving us with 6116 dose-response curves.

Focusing on dose-response curves from a subset of antibiotics that performed consistently, we found that the *R^2^* values for rough morphology strains increased as the median OD_unt_ increased (Fig. 2A) and the median CV OD_unt_ decreased (Fig. 2B). This trend was not seen with the type strains and was less pronounced for smooth morphology clinical strains. Using a combination of visual inspection, measurement of at least 80% growth inhibition (IC_75_ value available) and a minimum acceptable *R^2^* of 0.75, 4545 of 6116 (74%) dose-response curves passed our quality thresholds.(7) Dose-response curve success rates differed by morphology and drug (58-100% for smooth, Fig. 2C; 22-88% for rough, Fig. 2D; 14-100% for MPER ATCC, Fig. S2C; and 62-100% for MAB ATCC, Fig. S2D). Consistent with our previous work using type strains, we had difficulty generating dose-response curves with SQ109 (64% success rate) clofazimine (71%), bedaquiline (82%), and SPR719 (85%) for both type strains and smooth morphology strains.(7) Across all antibiotics, fewer dose-response curves from rough morphology strains met quality thresholds at 72 hours than at 120 hours, with the worst results seen for clofazimine (22% vs. 48%), SPR719 (34% vs. 62%), and SQ109 (26% vs. 46%) (Figs. 2C, 2D, S2C, and S2D). Taken together, these data suggest that the quality of dose-response curves is dependent on both the OD_unt_ and the antibiotic being tested. The OD_unt_ and the *R^2^* are therefore related but distinct and can be used as quality control metrics for AST using dose-response curves.

**Figure 2:**
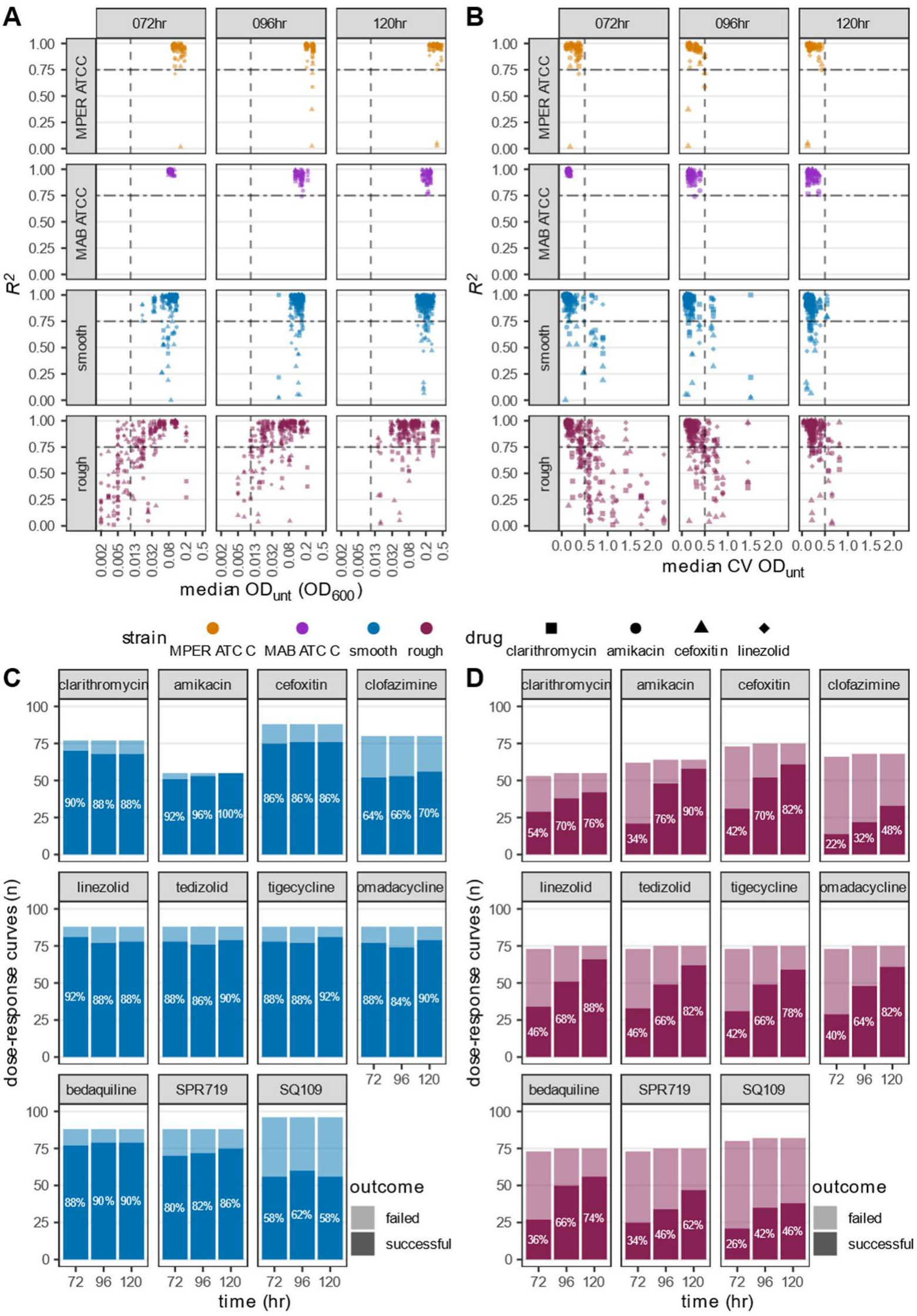
Quality of the dose-response curves for rough morphology strains improved with increase in median OD_unt_ and decrease in median CV OD_unt_. We used data from the four antibiotics (clarithromycin, amikacin, linezolid, and cefoxitin) which gave us consistently good results. Each point represents a single drug for a single strain from a single experiment. The horizontal line represents *R^2^* acceptance threshold of 0.75 and the vertical line represents the minimum median OD_unt_ threshold of 0.01 (A) or the maximum median CV OD_unt_ threshold of 0.5 (B). We also show the percentage of dose-response curves meeting quality control standards for smooth (C) strains and rough (D) strains for each drug. MPER ATCC, *Mycobacterium peregrinum* ATCC 700686; MAB ATCC, *Mycobacterium abscessus* subspecies abscessus ATCC 19977; smooth, smooth morphology clinical strains; rough, rough morphology clinical strains. OD_600_ optical density at 600 nm; OD_unt_, background-adjusted OD_600_ of antibiotic-untreated wells; median CV OD_unt_, median coefficient of variation of OD_unt_; hr, (hour).

### Normalizing the IC_50_ by the OD_unt_ reveals strain-specific differences in antibiotic activity

Because the IC_50_ (antibiotic concentration at 50% growth inhibition) is more precise than the MIC, we tested the hypothesis that it could be used to demonstrate strain-specific differences in antibiotic activity.(7, 12, 14) We calculated the geometric mean of the IC_50_ for all replicates of each strain-antibiotic combination at each time point, excluding geometric mean IC_50_ values calculated using fewer than three dose-response curves within a time category. The geometric mean IC_50_ values for different strains at each time point spanned a 4- to 16-fold range for each drug with values lower for rough morphology strains than for smooth morphology strains (Fig. 3A).

**Figure 3:**
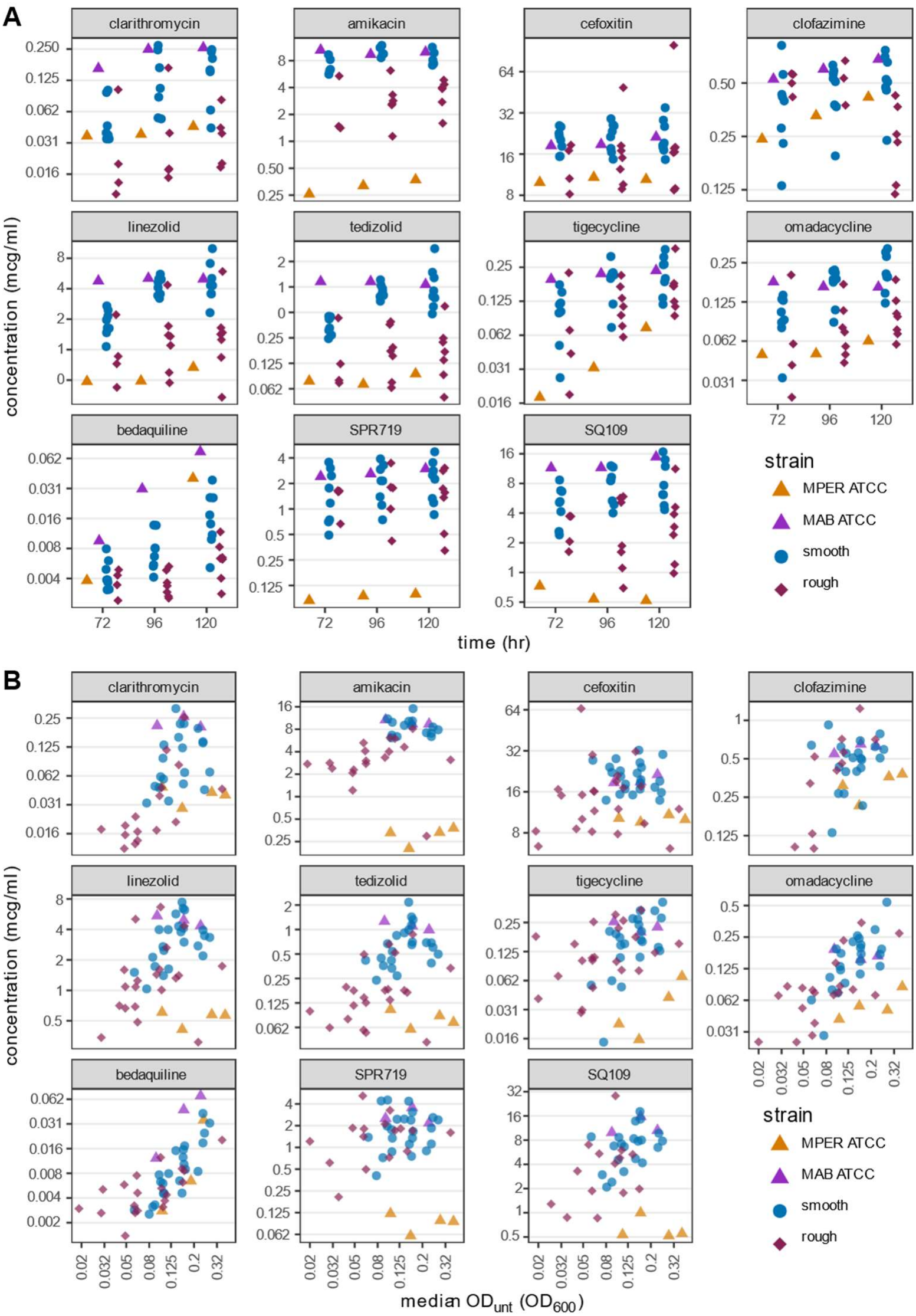
The interpretation of IC_50_ in relationship to OD_unt_. For each strain-drug pair, we calculated the geometric mean of the IC_50_ all replicates belonging to each time point (A) or median OD_unt_ (B) category. Each color-shape pair represents the two type strains, smooth morphology clinical strains, and rough morphology clinical strains. MPER ATCC, *Mycobacterium peregrinum* ATCC 700686; MAB ATCC, *Mycobacterium abscessus* subspecies abscessus ATCC 19977; smooth, smooth morphology clinical strains; rough, rough morphology clinical strains; IC_50_, antibiotic concentration at 50% growth inhibition; OD_600_ optical density at 600 nm; OD_unt_, background-adjusted OD_600_ of antibiotic-untreated wells; hr, (hour).

To account for differences in growth between strains, we used the median OD_unt_ to group all replicates of each strain-antibiotic combination into OD_600_ categories (described in methods) and calculated the geometric mean of the IC_50_ and the median of the median OD_unt_ of all values within a given OD_600_ category. We excluded geometric mean IC_50_ values calculated using fewer than three dose-response curves within an OD_600_. We found a linear relationship between the geometric mean IC_50_ values and the median of the median OD_unt_ (Fig. 3B), suggesting that measurements of antibiotic activity should account for differences in bacterial growth rates rather than rely on incubation duration.

We created a heatmap (Fig. 5) of the geometric mean of IC_50_ values from experiments with median OD_unt_ in the 0.08-0.125 OD_600_ category accounting for 1437 of 4545 (32%) of all dose-response curves. Because IC_50_ values are antibiotic-specific and should not be used to compare antibiotics, the geometric mean IC_50_ values were log2 transformed and scaled separately for each antibiotic; we used Kendall’s clustering (which makes no distributional assumptions and uses ranks) to create a distance matrix. One strain (CF00121) was excluded because there were insufficient IC_50_ values for all antibiotics, while CF00160 lacked enough data for clofazimine or SPR719. Four strains with amikacin resistance (CF00017, CF00088, CF00113, and CF00287) and two strains with acquired clarithromycin resistance (CF00160 and CF00287) did not produce dose-response curves and therefore did not have IC_50_ values available. MPER ATCC had the lowest geometric mean IC_50_ values across drugs, consistent with it being less drug-resistant than *M. abscessus*. Strains with high geometric mean IC_50_ values for a particular antibiotic might have lower geometric mean IC_50_ values for other antibiotics. For example, CF00160 had high geometric mean IC_50_ values against most antibiotics but the second-lowest IC_50_ against amikacin. On the other hand, CF00088 had a high geometric mean IC_50_ value for cefoxitin, but low values for most other antibiotics tested. The 50S ribosome-targeting antibiotics clustered together, separate from amikacin, which targets the 30S ribosome. There was a correlation between geometric mean IC_50_ values within the tetracycline (omadacycline and tigecycline) and oxazolidinone (linezolid and tedizolid) drug classes, suggesting that drugs within a class may have similar strain-specific activity. We could not identify clustering by morphology, subspecies, or amikacin and clarithromycin resistance patterns. These data demonstrate that antibiotic activity against *M. abscessus* is strain-specific and that antibiotics with related mechanisms of action may share similar activity.

### Dose-response curve metrics can identify inducible resistance to clarithromycin in five days

Identifying inducible clarithromycin resistance is complicated and it can take up to 14 days to detect inducible resistance using phenotypic methods (Table 1), leading to delays in initiation of effective treatment. We previously showed that changes in dose-response curve metrics can identify inducible resistance in MAB ATCC with only five days of incubation.(7) Using clinical strains across all three *M. abscessus* subspecies and both smooth and rough morphologies, we confirmed that increases in IC_75_, IC_90_, and IC_95_ are observed in strains predicted to have inducible clarithromycin resistance (by *erm*(41) sequence), but not in strains predicted to be susceptible to clarithromycin (Fig. 4). Strains with *rrl* mutations did not produce dose-response curves and could not be studied. This trend was less clear for rough morphology strains when categorized by time rather than OD_600_ category (Fig. S4). In contrast to our prior results with MAB ATCC, we were unable to demonstrate an increase in area under the curve at 25% growth inhibition (AUC_25_) or a decrease in Hill Slope as markers of inducible resistance, when categorizing growth by either time or ODunt (data not shown).(7) A single strain of *M. abscessus* subspecies *masilliense* MMAS (CF00091) was predicted to have a susceptible phenotype - as MMAS is associated with a truncated *erm*(41) - but demonstrated an increase in IC75, IC90, and IC95 values seen with inducible clarithromycin resistance. Inducible clarithromycin resistance in the presence of a truncated *erm*(41) is rare but has been noted (unpublished data Dr. Charles L. Daley). Similarly, a rough morphology strain of *M. abscessus* subspecies *abscessus* (CF00067) that was predicted to have inducible resistance did not show increases in IC values, although this was likely because median OD_unt_ values were relatively low (< 0.1 for 16/17 experiments, Figs. S1A and S1B). Our findings suggest that changes in dose-response curve metrics may allow the rapid detection of clarithromycin resistance even if genotypic prediction is incorrect.

**Figure 4:**
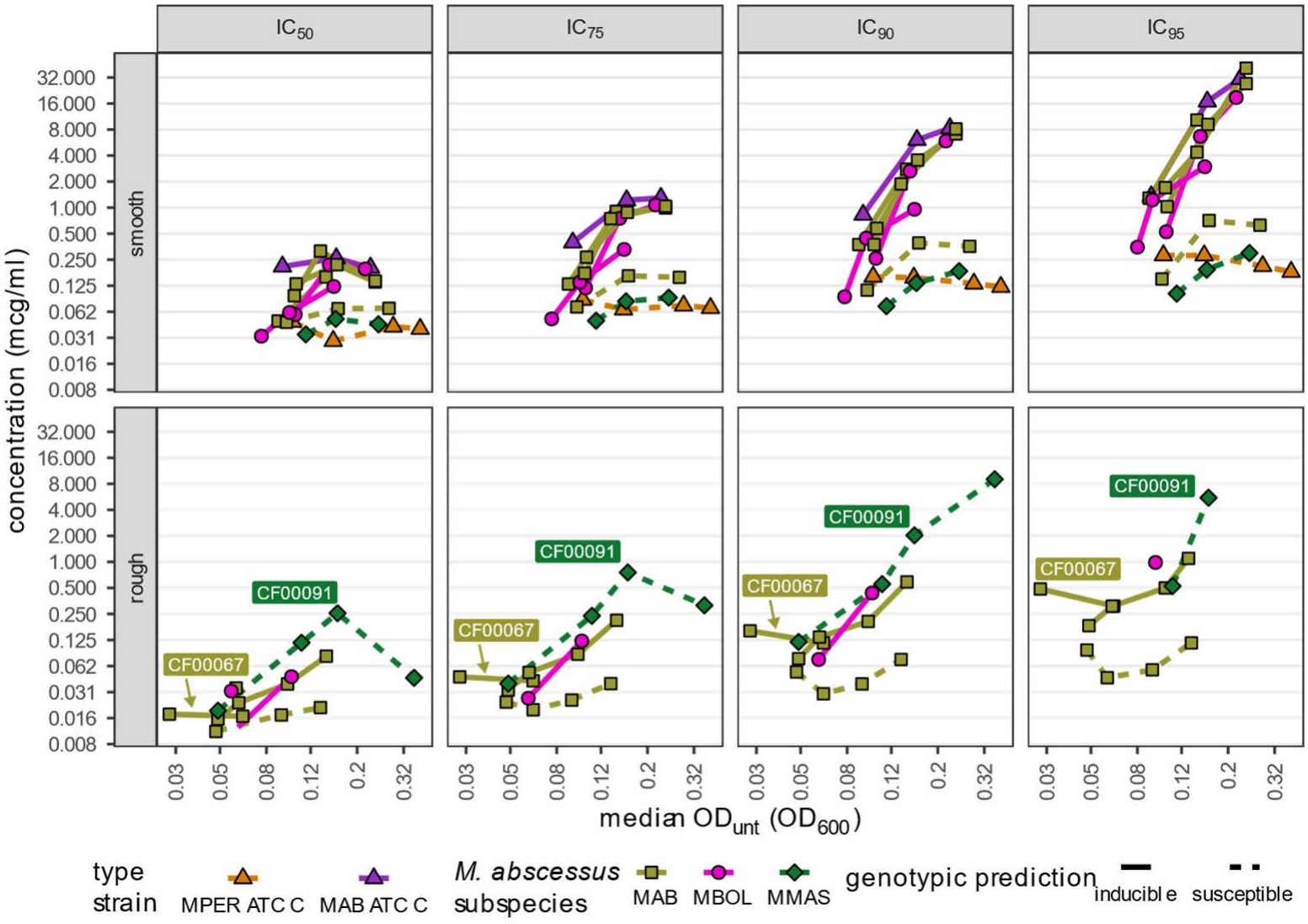
Dose-response curve metrics identify inducible resistance in clinical strains at 5 days. We used strains with clarithromycin susceptibility and inducible resistance to calculate the geometric mean of the IC_50_, IC_75_,IC_90_, and IC_95_ of all replicates within the corresponding median OD_unt_ category. Each color-shape combination is used to represent the two type strains and the three subspecies. A single line connects the values for each strain, with genotype represented by the line type. The clarithromycin phenotype was predicted using sequence of the *erm*(41) or subspecies identification using *rpoB* as discussed in Table 1. The arrows point to strains that either showed inducible phenotype when predicted to show susceptible phenotype (CF00091) or vice versa (CF00067) MPER ATCC, *Mycobacterium peregrinum* ATCC 700686; MAB ATCC, *Mycobacterium abscessus* subspecies *abscessus* ATCC 19977; smooth, smooth morphology clinical strains; rough, rough morphology clinical strains; MAB, *Mycobacterium abscessus* subspecies *abscessus;* MMAS, *Mycobacterium abscessus* subspecies *massiliense;* MBOL, *Mycobacterium abscessus* subspecies *bolletii*; IC_50_, antibiotic concentration at 50% growth inhibition; IC_75_, antibiotic concentration at 75% growth inhibition; IC_90_, antibiotic concentration at 90% growth inhibition; IC_95_, antibiotic concentration at 95% growth inhibition; OD_600_ optical density at 600 nm; OD_unt_, background-adjusted OD_600_ of antibiotic-untreated wells.

**Figure 5:**
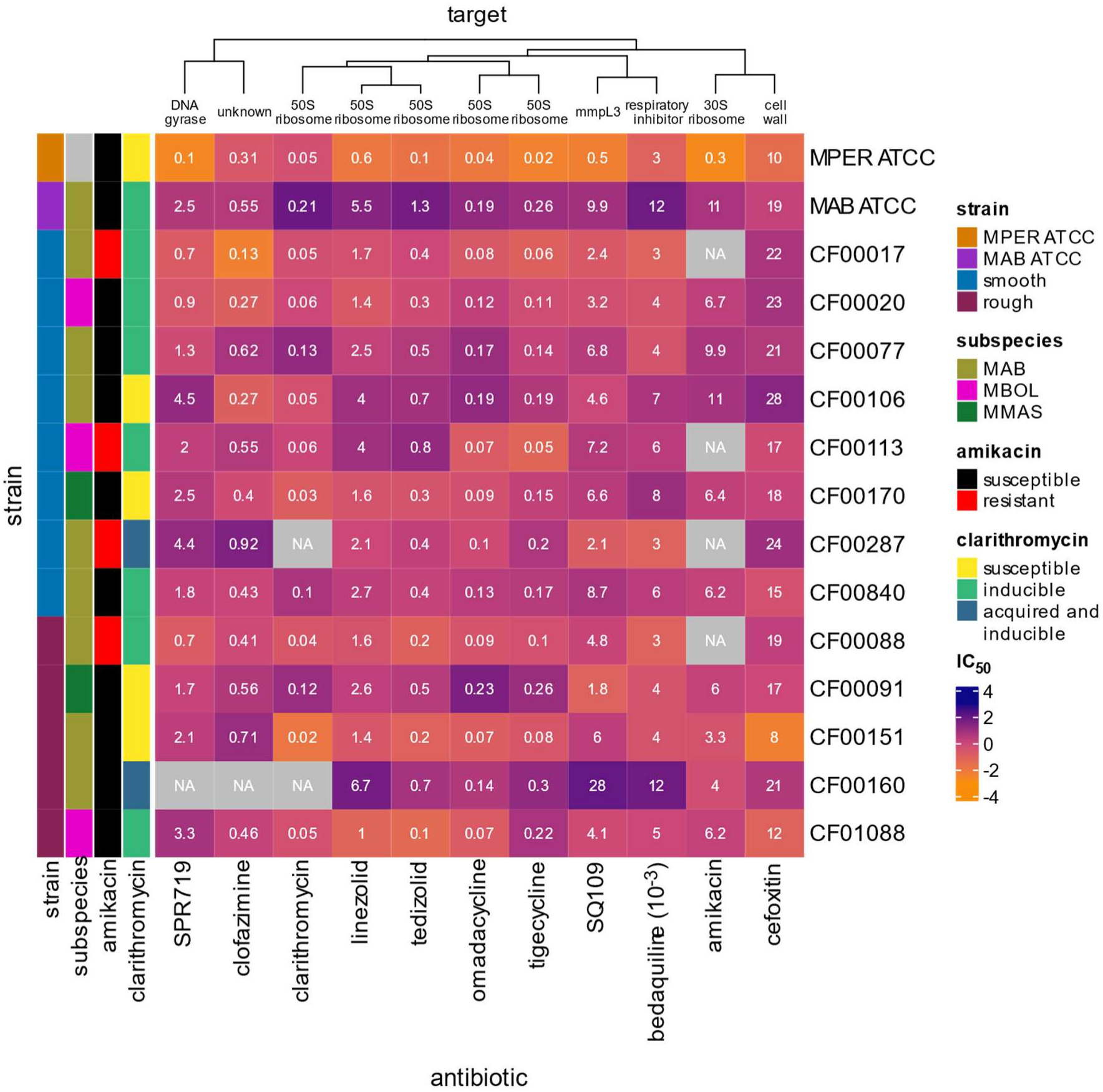
Strain-specific measurement of antibiotic activity. The number within each cell is the geometric mean of the IC_50_ of all replicates with a median OD_unt_ between 0.08 and 0.125 for each strain-drug combination. The color of the cell represents the log2 transformed and scaled geometric mean IC_50_ to allow comparison across different antibiotics; clustering is by antibiotic alone. The remaining colors on the legend are used to represent strain properties. MPER ATCC, *Mycobacterium peregrinum* ATCC 700686; MAB ATCC, *Mycobacterium abscessus* subspecies abscessus ATCC 19977; smooth, smooth morphology clinical strains; rough, rough morphology clinical strains; IC_50_, antibiotic concentration at 50% growth inhibition

## Discussion

AST is unreliable, unavailable, or unhelpful in selecting drugs other than clarithromycin for the treatment of *M. abscessus* infections.(7) Improved *M. abscessus* AST has the potential to change many aspects of antimicrobial treatment for this difficult-to-treat pathogen; this might ultimately translate into better patient outcomes. We use growth conditions identical to those used in clinical microbiology laboratories for NTM rapid grower AST to show that dose-response curves generated in 384-well plates using a digital drug dispenser and optical plate reader can form the basis for a novel *M. abscessus* AST that is more precise than what is currently available for clinical care.

Our results demonstrate that *M. abscessus* AST performed with dose-response curves may offer many advantages over methods currently used in clinical laboratories. First, using an optical plate reader rather than the unaided eye allowed us to measure and incorporate bacterial growth into the interpretation of dose-response curve metrics. The use of incubation time rather than the amount of bacterial growth for AST is based on the assumption that differences in strain growth rates or morphology do not affect MIC interpretation. We demonstrate that bacterial growth (OD_unt_) affects both dose-response quality and measurement of antibiotic activity, and that the median OD_unt_ and the CV OD_unt_ can be used as quality control metrics in addition to the *R^2^*.

Second, we identify the impact of colony morphology on measurements of antibiotic activity that are not accounted for in existing *M. abscessus* AST. Studies examining the impact of morphology on AST either report MICs at the same time point for all strains or do not specify when MICs were measured; none compare MIC readings at different time points.(11, 15, 16) We found that the formation and quality of dose-response curves for rough morphology strains depended on the OD_unt_. Despite its impact on cell solubility, growth rates, and clinical outcomes, the morphology of *M. abscessus* strains is not believed to affect AST.(1, 9–11, 15) This might be because existing methods are insensitive to the impact of colony morphology on AST; our use of the OD_unt_ and the IC_50_ indicates that *M. abscessus* morphology may affect AST results through differences in bacterial growth.

Third, by using the OD_unt_ to control for differences in bacterial growth, we show that the IC_50_ can identify strain-specific differences in antimicrobial activity. This finding is consistent with other studies that have identified strain-specific differences in antibiotic activity, tolerance, and resistance.(9, 17) Our results suggest that treatment of *M. abscessus* infections might require treatments designed using strain-specific antibiotic measurements instead of relying on standard multidrug regimens.(2)

Fourth, we use clinical strains with a variety of clarithromycin resistance patterns to confirm that dose-response curves can detect inducible clarithromycin resistance phenotypically faster than existing methods (five days vs. 14 days).(7) While we identified changes in IC values associated with inducible resistance, we did not see changes in other dose-response metrics such as the Hill Slope or AUC_25_, highlighting the importance of using clinical strains to confirm findings from type strains.(7) Clinical laboratories currently use a combination of phenotypic AST (5-14 days) and molecular assays to identify *M. abscessus* subspecies (*rpoB* gene), inducible clarithromycin resistance (*erm*(41) gene), and acquired resistance to clarithromycin and amikacin (*rrl* and *rrs* genes, respectively)(Table 1). All other drugs have AST results reported after five days of incubation. The use of molecular methods can provide results with hours and avoids the 14 days of incubation required for phenotypic identification of inducible clarithromycin resistance; however, this increases the workflow demands on the few clinical laboratories that perform NTM AST. Additionally, genotypic methods might miss inducible clarithromycin resistance despite a sequencing results suggesting a non-functional *erm*(41), as seen with one MMAS strain in our results (CF00091); this might be due to unknown determinants of inducible resistance in the *M. abscessus* genome. Dose-response curve AST has the potential to streamline *M. abscessus* AST by eliminating the need for sequencing or extended incubation to identify clarithromycin resistance, allowing clarithromycin results to be reported with AST results for all other drugs. This reduction in AST turnaround times may enable faster initiation of appropriate treatment for patients with *M. abscessus* infections.

Most of the study limitations were related to rough morphology strains, which tend to clump and grow more slowly than smooth morphology strains; we did not use Tween or tyloxapol to prevent clumping in our experiments, as they may affect AST results.(18) It was unclear if OD_600_ values for rough morphology strains reliably correlate with cell counts. We could not determine whether rough morphology strains were more or less resistant than smooth morphology strains, as the OD_unt_ of most rough morphology strains at 120 hours was lower than that of smooth morphology strains at 72 hours. Condensation under the plate seal despite replacement before each read might have been responsible for errors in OD_600_ measurements.(7) Our experiments allowed us to identify specific technical challenges posed by rough morphology strains that affect dose-response curve AST and provide guidance for future work. Our results could change with different thresholds median OD_unt_ and median CV OD_unt_ and *R^2^*. We excluded a high percentage of dose-response curves for clofazimine, bedaquiline, tigecycline, SPR719, and SQ109 due to issues with antibiotic volume and solubility at our stock concentrations, as described previously.(7) Lastly, the clinical relevance and impact of our findings on patient outcomes are unknown and will need to be determined using *in vivo* and clinical studies.

Dose-response curve AST has the potential to improve many aspects of the diagnosis and treatment of *M. abscessus* infections.(12) The precision of the IC_50_ can be used to study the impact and interactions of antibiotic resistance determinants (such as efflux pumps or porin mutations) that cause changes in antibiotic susceptibility that might not be identified with the MIC.(14, 19) Quantifying bacterial growth with the OD_unt_ could control for differences in strain growth rates and better determine if colony morphology truly does not affect antibiotic susceptibility. Using the IC_50_ instead of the MIC could enable strain-specific antibiotic dosing, thereby reducing drug toxicities that lead to treatment discontinuation.(7, 12) It might be easier to benchmark *in vitro* measurements against *in vivo* and clinical outcome studies, thereby increasing the predictive value of AST and improving antibiotic selection while limiting toxicities from ineffective drugs.(7, 12) Simplifying the identification of inducible clarithromycin resistance could lead to the earlier initiation of appropriate treatment and ultimately improve patient outcomes. While our experiments focus on *M. abscessus*, some of the potential benefits of using dose-response curves for AST may well apply to other drug-resistant pathogens.

In summary, we show that *M. abscessus* AST can be performed using dose-response curves. We identify quality control metrics for this novel AST method and demonstrate their use in accounting for differences in bacterial growth and morphology, thereby allowing the precise measurement of strain-specific differences in antibiotic activity. Lastly, we distinguish clinical strains with inducible clarithromycin resistance from clarithromycin-susceptible strains using only five days incubation.

## Materials and Methods

### Experimental procedure

Our experimental procedures are based on previously established protocols.(7) Single-use aliquots of bedaquiline, linezolid, SPR719, SQ109, tedizolid, and tigecycline (MedChemExpress; Monmouth Junction, New Jersey), clarithromycin, amikacin (Thermo Scientific Chemicals), and omadacycline (provided by Paratek Pharmaceuticals; King of Prussia, Pennsylvania) were prepared and frozen at −70° C; clofazimine (Thermo Scientific Chemicals) and cefoxitin sodium (MedChemExpress) were prepared fresh for each experiment. Amikacin, omadacycline, and cefoxitin sodium were dissolved in sterile water with 0.01% Triton-X added as per manufacturers instruction (https://tinyurl.com/yjvuynpc); all remaining antibiotics were dissolved in dimethylsulfoxide (DMSO).(7, 9)

We prepared frozen aliquots of 15 clinical strains that had previously undergone phenotypic AST in a reference clinical laboratory, with next-generation sequencing of the *erm*(41), *rrl*, and *rrs* genes to determine inducible clarithromycin resistance, constitutive clarithromycin resistance, and amikacin resistance, respectively (Table S1).(13) We used type strains of *Mycobacterium abscessus* subspecies *abscessus* ATCC 19977 (MAB ATCC) and *Mycobacterium peregrinum* ATCC 700686 (MPER ATCC), which are quality-control strains for rapidly growing NTM AST.(3, 6) Before each experiment, strains were subcultured on solid plates (Middlebrook 7H10 or 7H11) and incubated at 37°C for 5-10 days. Colonies were added to tubes pre-filled with 3mm zirconium beads and 100-200 µL of Middlebrook 7H9 (supplemented with 10% albumin-dextrose-catalase), and vortexed for approximately 20 seconds. Rough morphology strains and MPER ATCC were transferred to media bottles with 3ml Middlebrook 7H9 and smooth morphology strains and MAB ATCC in 5ml media and incubated in shaking incubator overnight at 37°C.

Antibiotics were dispensed in 384-well plates, with the edge wells containing media only. Antibiotics were dispensed in two-fold increments for either 10 or 13 doses per experiment. There were two replicates for each antibiotic per experiment, with randomization of wells to reduce plate effects. Antibiotic-untreated bacteria were added to a minimum of 22 wells per plate. The overnight cultures were used to prepare bacterial suspensions with an OD_600_ of 0.2; 100 μL of this suspension was added to 20 mL of cation-adjusted Mueller-Hinton Broth (CA-MHB, prepared fresh for each experiment) to create the final inoculum, which was dispensed into the 384-well plate (excluding the edge wells). For strains with low OD_600_ (<0.2) after overnight culture, the volume equivalent to 100 μL of 0.2 OD_600_ was added directly to 20 mL of CA-MHB. Plates were sealed with an optically clear plate seal and OD_600_ was measured in a plate reader; plates were then centrifuged at 480 g for 10 seconds in a plate centrifuge, and incubated in sealed plastic bags at 30 deg C for 5 days. Plates were read using an optical plate reader after 72, 96, and 120 hours of incubation, with plate seals replaced prior to each read.

### Plate read and dose-response curve metrics

For each plate and at each time point, the median of the OD_600_ of the edge wells containing media was used to calculate the background OD_600_ (OD_bckgd_). The OD_trt_ and OD_unt_ were calculated by subtracting the median OD_bckgd_ from the OD_600_ of each antibiotic-treated and -untreated well, respectively. We used all the OD_unt_ readings to calculate the median (median OD_unt_) and the median coefficient of variation (median CV OD_unt_).(20) The median OD_unt_ and the median CV OD_unt_ were used to measure strain growth. We created ordinal categories of OD_600_ such that there were five nearly equal-sized categories within each logarithmic increase in OD_600_; the upper bound of each category was 1.585 times the lower bound. For example, the breaks in the five categories between 0.0125 and 0.125 were 0.02, 0.032, 0.05 and 0.08, while the breaks between 0.03 and 0.3 were at 0.05, 0.08, 0.125, and 0.2. Breaks were rounded to 2 significant digits for display on graphical axes.

For each antibiotic, the growth inhibition at concentration *i* was calculated by using the formula.

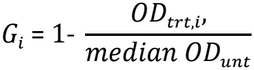

Three-parameter Hill curve functions were used to generate dose-response curves from the growth inhibition values; the *R^2^* value was used to measure the quality of the curve.(7) Dose-response curves were visually inspected and annotated if no dose-response curve was formed. We obtained dose-response curve metrics from the Hill curve using an established computational pipeline.(7)

The Tufts Medicine and Tufts University Institutional Review Board deemed this work as not involving human subjects and therefore review and IRB approval were deemed as not required.

## Acknowledgments

HP would like to thank: Ms. Hanna Clutterbook-Cook for feedback on the manuscript, Dr. Daniel Diekema from Maine Health for highlighting the differences in IC_50_ values for smooth and rough strains, Dr. Shannon Kasperbauer from National Jewish Health for permission to adapt Table 1 from her talk, and Dr. Perry Riggle from Tufts Media Kitchen for preparing fresh media for each experimental run.

## Author Contributions

HP’s roles included conceptualization, methodology, investigation, validation, formal analysis, investigation, data curation, visualization and writing the original draft. MEK wrote code to generate dose-response curves. HN wrote code for visualization of dose-response curves. KD was involved with investigation. VC provided resources and helped with methodology. CLD provided resources and supervision. BBA provided resources, methodology, and supervision All the authors were involved in review and editing of the manuscript.

